# AhRR modulates thermogenic adipose tissue plasticity through adipocyte-intrinsic alterations

**DOI:** 10.64898/2026.12.15.774104

**Authors:** Frederike J. Graelmann, Jiangyan Yu, Melina Jax, Staffan Hildebrand, Birte Niemann, Yasmin Majlesain, Cara Friemel, Philip Hatzfeld, Jelena Zurkovic, Laura Puetz, Mickel Mikhael, Núria Rodriguez-Verdaguer, Dagmar Wachten, Christoph Thiele, Alexander Pfeifer, Jan Hasenauer, Heike Weighardt, Irmgard Förster, Laia Reverte-Salisa

**Affiliations:** Immunology and Environment, Life & Medical Sciences (LIMES) Institute, University of Bonn, Bonn, Germany; Computational Biology, Life & Medical Sciences (LIMES) Institute, University of Bonn, Bonn, Germany; Institute of Clinical Genetics and Genomic Medicine, University Hospital Würzburg, Würzburg, Germany; Institute of Pharmacology and Toxicology, Biomedical Center, University Hospital Bonn, Bonn, Germany; Biochemistry & Cell Biology of Lipids, Life & Medical Sciences (LIMES) Institute, University of Bonn, Bonn, Germany; Department of Biophysical Imaging & Molecular Physiology Institute of Innate Immunity, University of Bonn, University Hospital Bonn, Bonn, Germany

## Abstract

Obesity and related metabolic diseases represent an increasing challenge to human health, underscoring the need to identify mechanisms regulating systemic energy expenditure. Cold-induced activation of thermogenic adipose tissues is known to improve metabolic homeostasis. The Aryl hydrocarbon Receptor (AhR) is a ligand-activated transcription factor with key roles in immune and metabolic regulation. Importantly, AhR is regulated by the AhR Repressor (AhRR) via transcriptional feedback. Here, we show that global AhRR deficiency protects thermogenic adipose tissue from diet-induced degeneration and immune cell infiltration. Moreover, AhRR loss enhances cold-driven thermogenic gene expression in brown adipose tissue (BAT) and browning of inguinal white adipose tissue (WATi). Single-cell transcriptomic analysis of WATi reveals AhRR-dependent changes in macrophage identity and intercellular communication with adipocyte precursors. Myeloid-specific AhRR deletion alone, however, does not affect cold-induced thermogenic adaptation. In contrast, adipocyte-specific AhRR deficiency increases mitochondrial respiration in BAT *ex vivo* and thermogenesis *in vivo*. Collectively, our findings identify AhRR as a negative regulator of thermogenic remodeling, linking adipocyte-intrinsic AhRR signaling to the preservation of thermogenic adipose tissue and systemic energy homeostasis.

## Introduction

In the last decades, the incidence of obesity has increased globally, and currently, over 890 million adults worldwide are estimated to be living with this condition (WHO, 2026). Importantly, obesity is associated with a wide range of comorbidities, including type 2 diabetes, cardiovascular diseases, cancer, and neurological disorders (Hildebrand & Pfeifer, 2025). Overweight and obesity result from an imbalance of energy intake and energy expenditure (EE) (Hruby *et al*, 2016). The caloric excess is stored in the white adipose tissue (WAT), which consequently undergoes pathological remodeling accompanied by immune cell infiltration. In contrast to WAT, brown (BAT) and beige adipose tissues dissipate energy as heat via the uncoupling protein 1 (UCP1)-mediated uncoupling of ATP production, resulting in increased uptake of plasma glucose and free fatty acids during cold exposure. Hence, in recent years, it has been proposed that inducing the appearance of thermogenic adipose tissue can contribute to an increase in EE and thereby counteract the development of obesity (Yoneshiro *et al*, 2013; Becher *et al*, 2021).

The Aryl hydrocarbon Receptor (AhR) is a ligand-activated transcription factor primarily known for its role in xenobiotic metabolism. Beyond environmental chemicals, dietary and endogenous ligands have also been reported to activate AhR (Coumoul *et al*, 2026). Activation of AhR triggers the transcription of the AhR Repressor (AhRR), which limits AhR’s transcriptional capacity. Importantly, the AhR signaling pathway has been proposed as a central regulatory node in the maintenance of energy homeostasis. Loss of AhR protects mice from diet-induced obesity (DIO) by enhancing EE (Xu *et al*, 2015). However, global deletion of AhRR also confers protection against DIO in mice (Graelmann *et al*, 2024). Interestingly, AhR and AhRR show differential expression patterns across various tissues, making AhRR a master regulator of the AhR signaling pathway in a cell-type-specific manner (Diny *et al*, 2022; Brandstätter *et al*, 2016). This highly restricted expression pattern of the AhRR as opposed to the broader expression of AhR raises intriguing questions regarding the mechanisms underlying its cell-type-specific expression within the same tissue. Importantly, the functional role of AhRR in specific cellular subsets and its contribution to the regulation of AhR signaling remain to be elucidated.

Here, we show that ablation of AhRR promotes thermogenic adipose tissue plasticity. Through genetic deletion, we report that AhRR contributes to diet-induced thermogenic decline, accompanied by alterations in myeloid cell infiltration and macrophage lipid metabolism. Notably, loss of AhRR amplifies cold-induced thermogenic remodeling in both BAT and inguinal WAT (WATi). Mechanistically, we identify adipocyte-intrinsic, rather than myeloid-specific, AhRR deficiency as the primary driver of these effects, resulting in increased adipocyte mitochondrial respiration and elevated cold-induced thermogenic gene expression and EE. Together, our findings establish AhRR as a critical regulator of adipocyte function and systemic energy homeostasis.

## Results

### AhRR deficiency preserves thermogenic adipose tissue integrity and reshapes myeloid cell composition during DIO

A high BMI and the progression of obesity are associated with whitening of BAT and expansion of WAT, accompanied with reduced browning. We previously identified AhRR acting as a rheostat in diet-induced metabolic syndrome, primarily linked to structural changes in the liver and WATg (Graelmann *et al*, 2024). Notably, AhRR-deficient mice fed a high fat diet (HFD) for 14 weeks were protected from excessive weight gain, hepatic steatosis, and gonadal WAT (WATg) expansion. Since BAT and WATi are highly plastic tissues that readily adapt to environmental factors, we postulated that, upon HFD feeding, AhRR expression prevents remodeling of thermogenic adipose tissues thereby promoting obesity. To investigate how AhRR influences diet-induced thermogenic remodeling (Fig. 1A), BAT and WATi from global AhRR-deficient (AhRR^−/−^) mice fed a HFD were analyzed. Compared with wild-type (WT) HFD mice, the BAT of AhRR^−/−^ HFD mice exhibited reduced whitening and monocyte/macrophage infiltration together with higher *Ucp1* expression, while BAT weight remained unchanged (Fig. 1B-E). Consistent with these findings, AhRR^−/−^ HFD mice showed reduced WATi weight along with higher expression of the thermogenic marker genes *Ucp1* and *Prdm16* compared to WT HFD mice without detectable histological alterations (Fig. 1F-H). Moreover, no increase in monocyte or macrophage infiltration was observed in the WATi of AhRR^−/−^ HFD mice compared to WATi of control diet (CD) mice, in contrast to the marked surge detected in WT HFD mice (Fig. 1I). Additionally, single-cell RNA sequencing of the WATi stromal vascular fraction (SVF) of mice fed a 14-week CD or HFD was performed. Subsequent clustering identified 25 clusters in the dataset, including adipocyte precursors, myeloid immune cells, lymphoid immune cells, and endothelial cells (ECs) (Fig. 1J). As expected, WT HFD mice showed enrichment of myeloid cells, including monocytes and macrophages, compared to CD-fed controls. In contrast, myeloid cell abundance was reduced in AhRR-deficient HFD mice compared to WT HFD mice (Fig. 1K), corroborating our previous analysis and suggesting that AhRR deficiency limits inflammatory myeloid cell infiltration during DIO.

**Figure 1:**
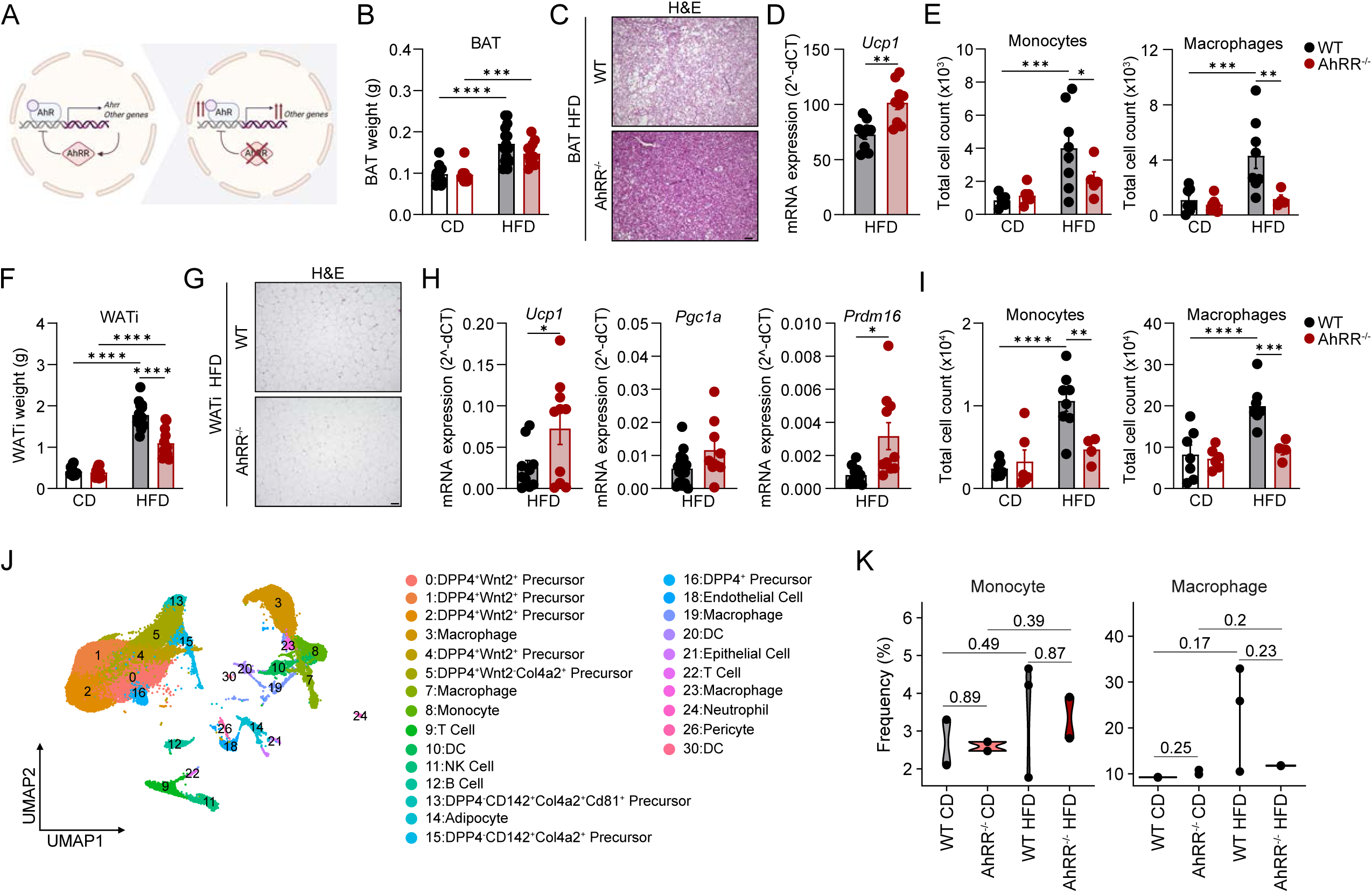
AhRR deficiency preserves thermogenic adipose tissue integrity during diet-induced obesity. (**A**) Schematic representation of the consequences on AhR signaling derived from AhRR-deficiency. (**B-K**) AhRR^−/−^ and WT mice were fed a control diet (CD) or a high fat diet (HFD) for 14 weeks. (**B**) BAT weight at the end of the dietary challenge. n=11-14. (**C**) Representative haematoxylin and eosin (H&E) staining of BAT. Scale bars, 80 µm. (**D**) *Ucp1* expression in the BAT of HFD mice. n=9. (**E**) Flow cytometric analysis of total cell counts of the myeloid immune cell subsets of BAT SVF from WT and AhRR^−/−^ mice. n=4-8. Cells were gated for living single CD45^+^ cells. Macrophages were identified as CD11b^+^ F4/80^+^ and monocytes were gated as CD11b^+^ Ly6C^+^ cells. (**F**) WATi weight at the end of the dietary challenge. n=11-14. (**G**) Representative H&E staining of WATi. Scale bars, 80 µm. (**H**) mRNA expression profile of the WATi of HFD mice. n=9. (**I**) Flow cytometric analysis of total cell counts of the myeloid immune cell subsets of WATi SVF from WT and AhRR^−/−^ mice. n=4-8. (**J**) UMAP projection of all sequenced SVF cells from WATi. Cells are colored by annotated cell type based on canonical marker expression. (**K**) Relative frequencies in % of monocytes and macrophages across conditions Each dot represents a biological independent animal. Error bars represent mean ± SEM. *p < 0.05, **p ≤ 0.01, ***p ≤ 0.001, ****p ≤ 0.0001. Data in (B, E, F, I) were analyzed by two-way ANOVA with Tukey multiple comparisons test and (D, H) by unpaired Student’s t-test. Statistics used for the single-cell sequencing analysis in (J, K) are described under *Transcriptomics analysis*.

Taken together, these findings indicate that AhRR contributes to increased lipid deposition, thermogenic decline, and myeloid cell infiltration in BAT and WATi during DIO.

### AhRR deficiency amplifies cold-driven thermogenic gene expression

Given the influence of AhRR deficiency on thermogenic adipose tissues in the context of DIO, we next investigated if lack of AhRR could also impact cold-induced thermogenesis. Therefore, WT and AhRR^−/−^ mice were housed at decreasing ambient temperatures. At room temperature (23°C) AhRR^−/−^ mice exhibited a body weight comparable to that of control WT animals, despite having significantly reduced WATi and WATg weights and showing no differences in food intake (Suppl. Fig. 1A–C). In addition, AhRR^−/−^ mice displayed reduced EE, even when adjusted to body weight (Fig. 2A). After 3 days of cold acclimation at 16°C, AhRR^−/−^ mice responded to the reduced ambient temperature similarly to WT controls, with no differences in EE (Fig. 2B). In addition, body weight and food intake remained unchanged (Suppl. Fig. 1D-E). To further assess thermogenic function under maximal stimulation, we housed AhRR^−/−^ and WT mice at 4°C for one week to promote full BAT activation and induce browning of WATi. Consistent with the results obtained at 16°C, prolonged cold exposure did not result in genotype-dependent differences in EE or food intake (Fig. 2C; Suppl. Fig. 1F).

**Figure 2:**
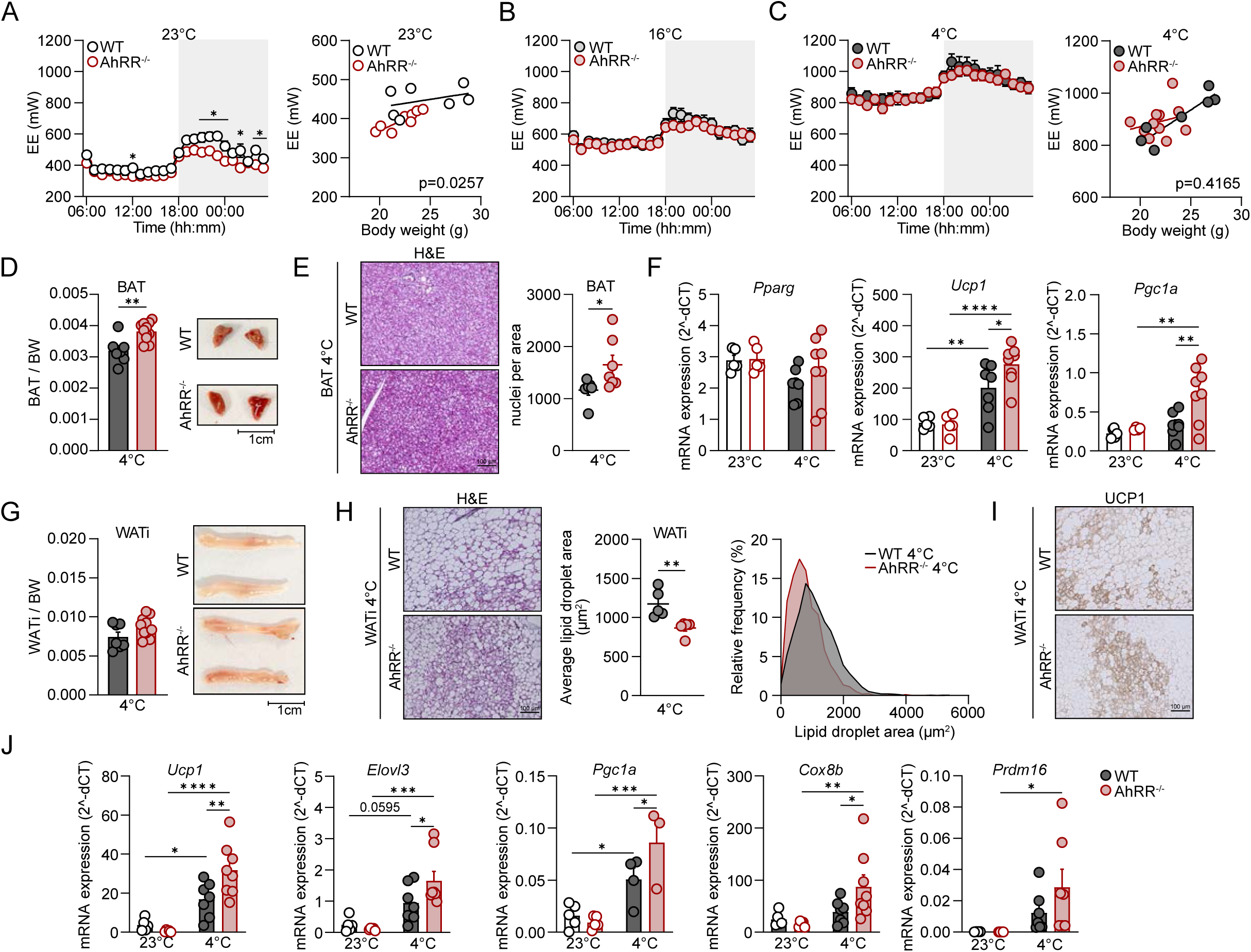
AhRR deficiency enhances cold-induced thermogenic remodeling in adipose tissues. (**A**) Energy expenditure (EE) of AhRR^−/−^ and WT mice housed at 23°C (left) and Analysis of Covariance (ANCOVA) (right). n=7-8. (**B**) EE of AhRR^−/−^ and WT mice housed at 16°C for 3 days. n=7-8. (**C**) EE of AhRR^−/−^ and WT mice housed for 1 week at 4 °C (left) and ANCOVA (right). n=7-11. (**D-J**) AhRR^−/−^ and WT mice housed for 1 week at 4 °C. (**D**) BAT mass per body weight (left) and representative macroscopy image. Scale bar, 1 cm (right). n=7-11. (**E**) Representative H&E staining of BAT (left). Scale bars, 100 µm. Quantification of haematoxylin-stained nuclei per area (right). n=6-7. (**F**) *Pparg*, *Ucp1* and *Pgc1a* mRNA expression in BAT of mice housed at 23°C or at 4°C for 1 week. n=5-8. (**G**) WATi mass per body weight (left) and representative macroscopy image. Scale bar, 1 cm (right). n=7-11. (**H**) Representative H&E staining of WATi. Scale bars, 100 µm (left). Average lipid droplet area in the WATi and relative frequency of lipid droplet size (right). n=5. (**I**) Representative UCP1-DAB staining of the WATi. Scale bars, 100 µm. (**J**) mRNA expression profile of WATi of mice housed at 23°C or at 4°C for 1 week. n=5-8. Each dot represents a biological independent animal. Error bars represent mean ± SEM. *p < 0.05,**p ≤ 0.01, ***p ≤ 0.001, ****p ≤ 0.0001. Data in (A, B, C) were analyzed by two-way ANOVA and correlation to body weight was perfomed by simple linear regression. Data in (D, E, G, H) were analyzed by unpaired Student’s t-test and (F, J) by two-way ANOVA with Tukey multiple comparisons test.

In light of the observed shift in EE from room temperature to cold conditions in AhRR-deficient mice, we hypothesized that AhRR^−/−^ mice adjust for their lower EE at 23°C through an enhanced tissue-level thermogenic response, thereby increasing EE to WT levels during cold exposure. Previous studies have demonstrated that cold acclimation promotes BAT expansion to enhance thermogenic capacity and maintain body temperature (Reverte-Salisa *et al*, 2024). Consistent with our hypothesis, exposure to 4°C resulted in higher BAT mass and cell density in AhRR^−/−^ mice compared to WT (Fig. 2D-E). This increase was accompanied by higher expression of the key thermogenic marker genes *Ucp1* and *Pgc1a*, without differences in *Pparg* expression (Fig. 2F). In addition, WATi from AhRR^−/−^ mice exhibited more pronounced browning features with a significant decrease in adipocyte lipid droplet area and a higher frequency of smaller droplets compared to WT (Fig. 2G-H). In line with these results, WATi from cold-exposed AhRR^−/−^ mice consistently showed increased expression of thermogenic marker genes such as *Ucp1*, *Elovl3, Pgc1a*, and *Cox8b* compared to WATi from cold-exposed WT mice (Fig. 2 I-J).

Together, these findings support the notion that AhRR deficiency enhances thermogenic remodeling in both brown and white adipose tissue depots.

### AhRR regulates macrophage heterogeneity and intercellular communication in the adipose tissue

Since regulation of the AhR signaling pathway appears to be tightly involved in thermogenic reprogramming, we reanalyzed published single-cell RNA sequencing data from BAT of cold-exposed mice (Burl *et al*, 2022) comprising adipose tissue stromal cells (ASC), ECs, and immune cells (Fig. 3A). *Ahr* was found to be most highly expressed in immune cells and ECs. Moreover, *Ahr* expression in immune cells was particularly abundant in response to cold, whereas its expression in ECs was downregulated under these conditions (Fig. 3B-C). Next, analysis of AhRR-positive SVF cells in AhRR^EGFP^ reporter mice was performed. Notably, among myeloid cells, monocytes displayed the highest frequency of basal AhRR expression in both BAT and WATi (Suppl. Fig. 2A).

**Figure 3:**
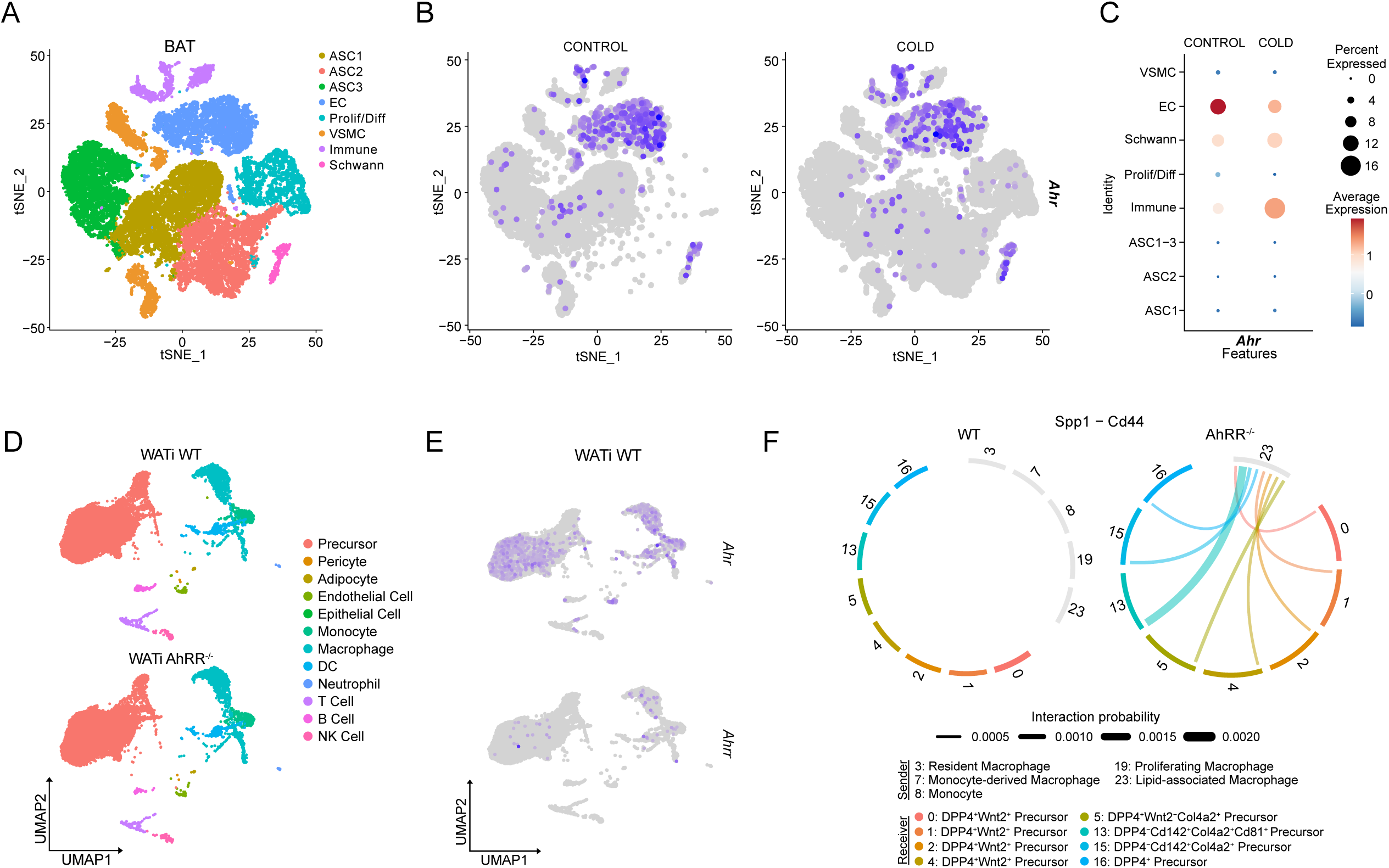
*Ahr* and *Ahrr* are highly expressed in macrophages across thermogenic adipose tissues. (**A-B**) t-SNE plot generated from published data (GSE207707) featuring plots showing *Ahr* expression across BAT cell populations following cold exposure. (**C**) Dot-plot showing the relative expression of *Ahr* in the different populations in control and cold conditions. ASC: Adipocyte tissue stromal cells; EC: Endothelial cells; Prolif/Diff: Proliferating/Differentiating ASCs; VSMC: Vascular smooth muscle cells; Immune: Immune cells; Schwann: Schwann cells. (**D-F**) Analysis of single-cell RNA sequencing data from the WATi SVF of AhRR^−/−^ and WT mice. (**D**) UMAP projection of SVF cells from WATi of WT and AhRR^−/−^ mice. Cells are colored by the annotated major cell types based on canonical marker expression. (**E**) *Ahr* and *Ahrr* expression in all WT samples across cell populations depicted as Feature Plot. (**F**) Circos plot depicting inferred communication networks for Spp1 signaling via CD44. Chord color corresponds to the receiver cell type, and the width of the chord indicates the interaction probability (strength of communication). Statistics used for the single-cell sequencing analysis are described under *Transcriptomics analysis*.

To better understand the cellular and molecular mechanisms of the AhRR-dependent regulation of adipose tissue remodeling, we further analyzed our single-cell RNA sequencing data from WATi of WT and AhRR^−/−^ mice, focusing on the CD groups (Fig. 3D). As expected, *Ahr* transcripts were detected in most cell populations, including myeloid immune cells, early adipocyte progenitors, and ECs, whereas *Ahrr* expression was predominantly restricted to myeloid cells, consistent with our previous findings (Fig. 3E) (Graelmann *et al*, 2024). Given the *Ahrr* expression pattern, all annotated monocyte and macrophage clusters (Clusters 3, 7, 8, 19, 23) were reanalyzed separately (Suppl. Fig. 2C). Differential gene expression (DEG)-based gene set enrichment analysis (GSEA) between clusters and comparison with published marker genes identified four distinct macrophage subtypes. Cluster 3 comprised resident macrophages (*Lyve1, Cd163, Apoe*), likely of embryonic origin, while Cluster 7 (*Cx3cr1, Ly6c2, Ccr2*) corresponded to monocyte-derived macrophages and Cluster 8 (*Ccr2*, *Lyz1*) to monocytes. Additional clusters included proliferating macrophages (Cluster 19) and lipid-associated macrophages (LAMs; Cluster 23: *Lpl, Trem2, Cd36*) (Suppl. Fig. 2C). Gene ontology analysis of Cluster 23 confirmed enrichment for ‘lipid storage’, ‘lipid transport’, and extracellular matrix remodeling pathways (Suppl. Fig. 2D). Interestingly, while in WT samples, LAMs were nearly absent, AhRR^−/−^ mice displayed significantly elevated LAM frequencies in comparison (Suppl. Fig. 2D). Since the defining feature of LAMs is the pronounced accumulation of lipid droplets, lipidomic analysis was performed on WT and AhRR^−/−^ bone marrow–derived macrophages (BMMs) following treatment with LPS, known to induce rapid lipid accumulation (van Dierendonck *et al*, 2022). The most relevant lipid species associated with LAMs were examined, and triglycerides (TAG) were found to be markedly dysregulated in AhRR^−/−^ BMMs (Suppl. Fig. 2E). Notably, AhRR-deficient BMMs exhibited reduced basal TAG levels compared to WT BMMs. Upon LPS stimulation, WT BMMs showed increased TAG accumulation, whereas this response was significantly blunted in AhRR^−/−^ BMMs, indicating that AhRR^−/−^ BMMs differentially reshape their lipidome under inflammatory activation (Suppl. Fig. 2F).

Building on the distinct phenotype of AhRR-deficient macrophages, we performed CellChat analysis across all WATi SVF cell types to assess predicted intercellular communication. Macrophages exhibited extensive interaction networks, particularly with adipogenic precursor cells (Suppl. Fig. 2G). Among the identified intercellular communication pathways between monocytes/macrophages and preadipocytes, the Spp1-CD44 signaling pathway was particularly enriched in LAM-to-preadipocyte signaling and thereby exclusive to AhRR-deficient mice, compared to WT controls (Fig. 3F). Interestingly, macrophage-derived osteopontin (OPN, encoded by *Spp1*) promotes the recruitment of CD44-expressing, PDGFRα-positive adipocyte progenitor cells, while its deficiency impairs progenitor recruitment, proliferation, and differentiation during β3-adrenergic-induced browning of the WATi (Lee *et al*, 2013). Hence, our data further suggest that AhRR might be involved in adaptive thermogenesis by shaping cellular interactions involved in thermogenic remodeling.

### AhRR expression in myeloid cells is dispensable for cold-induced adaptation and thermogenic reprogramming

Next, we hypothesized that loss of AhRR in myeloid cells could influence cold-induced thermogenesis by triggering the appearance of thermogenic adipocytes. To this end, AhRR^fl/fl^ mice were crossed with LysM^Cre^ mice (AhRR^fl/fl^ LysM^Cre^, hereafter AhRR^mKO^). Following one week at 4°C, AhRR^mKO^ did not display major differences in EE, body composition or food consumption compared to cold-exposed control mice (Fig. 4A, Suppl. Fig. 3A-C). Since BAT and WATi from global AhRR-deficient mice underwent substantial thermogenic reprogramming, BAT and WATi from cold-exposed AhRR^mKO^ and AhRR^fl/fl^ mice were isolated and characterized. No major differences were observed in BAT mass, tissue structure or *Ucp1* expression between cold-exposed AhRR^mKO^ and AhRR^fl/fl^ mice (Fig. 4B-D). Similar results were observed for WATi (Fig. 4F-G, Suppl. Fig. 4D). Interestingly, the total cell number of monocytes and macrophages in BAT increased in response to cold in both experimental groups, with the cell number in AhRR^mKO^ mice being lower than in AhRR^fl/fl^ upon cold exposure (Fig. 4H). In WATi, in contrast, a slight increase in the number of monocytes was observed in AhRR^mKO^ compared to cold-exposed control mice (Fig. 4I). Since our previous CellChat analysis predicted a higher frequency of interactions between macrophages and preadipocytes and ECs, we next analyzed whether the loss of AhRR in myeloid cells would trigger changes in the abundance of these cell types. However, no significant differences across genotypes could be detected in ECs or preadipocytes (Suppl. Fig. 4E-H).

**Figure 4:**
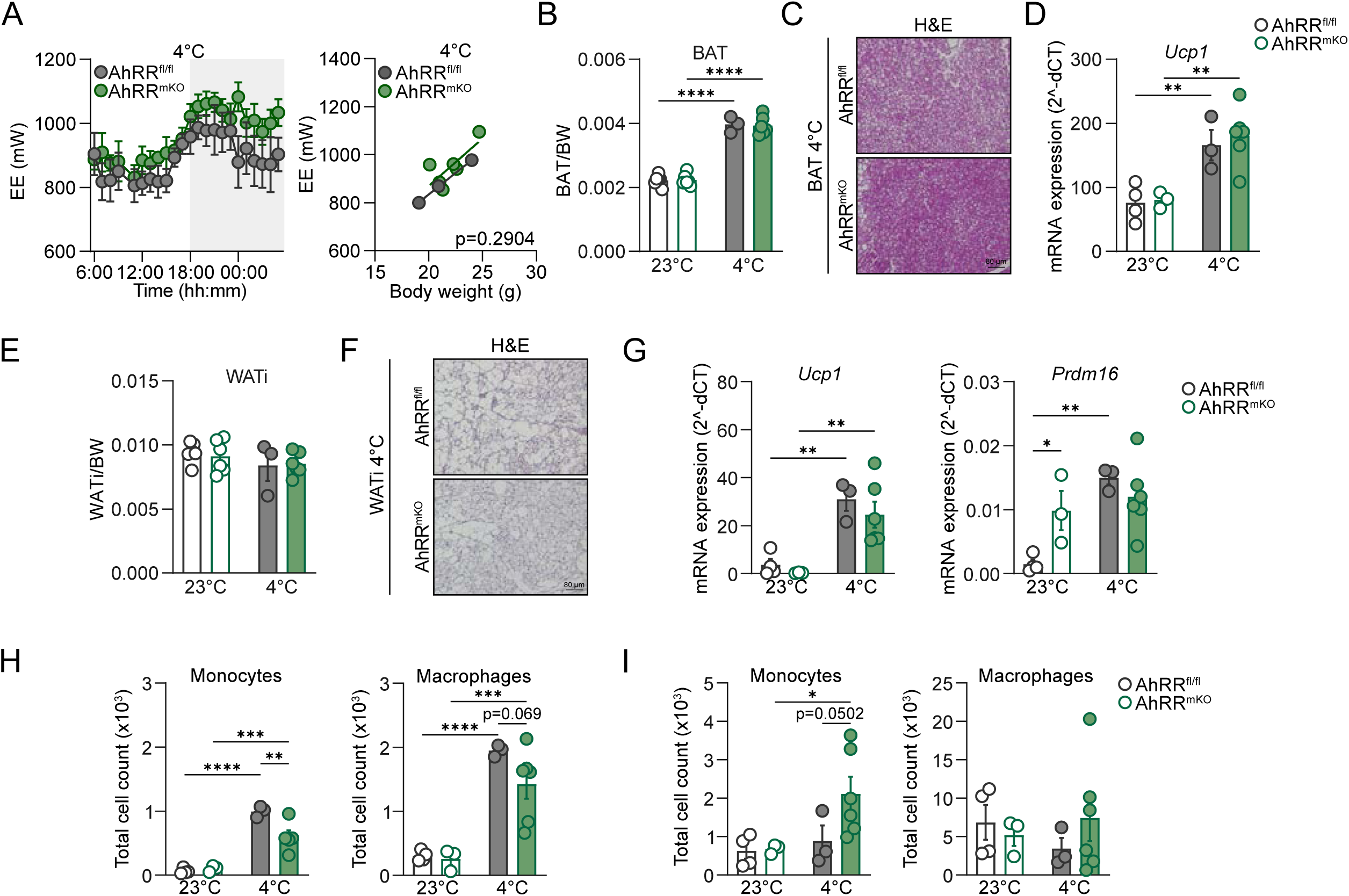
Myeloid-specific AhRR deficiency does not alter cold-induced thermogenic adaptation. (**A**) EE of AhRR^mKO^ and AhRR^fl/fl^ mice housed for 1 week at 4 °C (left) and ANCOVA (right). n=3-6. (**B**) BAT mass per body weight. n=3-6. (**C**) Representative H&E staining of BAT. Scale bars, 80 µm. (**D**) *Ucp1* expression in the BAT of mice housed at 23°C or at 4°C for 1 week. n=3-6. (**E**) WATi mass per body weight. n=3-6. (**F**) Representative H&E staining of WATi. Scale bars, 80 µm. (**G**) *Ucp1* and *Prdm16* expression in the WATi of mice housed at 23°C or at 4°C for 1 week. n=3-6. (**H-I**) Flow cytometric analysis of total cell counts of the myeloid immune cell subsets in the BAT SVF (**H**) and the WATi SVF (**I**). n=3-6. Cells were gated for living single CD45^+^ cells. Macrophages were identified as CD11b^+^ F4/80^+^ and monocytes were gated as CD11b^+^ Ly6C^+^ cells. Each dot represents a biological independent animal. Error bars represent mean ± SEM. *p < 0.05, **p ≤ 0.01, ***p ≤ 0.001, ****p ≤ 0.0001. Data in (A) were analyzed by two-way ANOVA and correlation to body weight was performed by simple linear regression. Data in (B, D, E, G, H, I) were analyzed by two-way ANOVA with Tukey multiple comparisons test.

Altogether, despite alterations in immune cell composition within thermogenic depots, specific loss of AhRR in myeloid cells did not translate into functional or molecular changes in BAT or WATi of cold-exposed mice.

### Adipocyte-intrinsic AhRR deficiency drives cold-induced thermogenic remodeling

To assess whether a lack of AhRR in adipocytes was responsible for the increased thermogenic remodeling observed in global AhRR-deficient mice, we differentiated brown adipocytes (BAs) from WT and AhRR^−/−^ mice and measured they oxygen consumption rate (OCR) using a Seahorse Mitochondrial Stress test. *In vitro* differentiated AhRR-deficient BAs displayed increased basal and maximal respiration alongside enhanced ATP production and proton leak (Fig. 5A-B). Following these results, we isolated and cultured white adipocytes (WAs) from the WATi. To mimic the browning effects observed after long-term cold exposure, white preadipocytes from WT and AhRR^−/−^ mice were differentiated in the presence of the beta-adrenergic agonist isoprenaline (Fig. 5C). In line with our *in vivo* findings, isoprenaline-treated AhRR-deficient white adipocytes showed higher expression levels of *Ucp1* and *Elovl3* and thereby, browning, without altering the expression of classical adipogenic markers such as *Fabp4* and *Pparg* (Fig. 5D).

**Figure 5:**
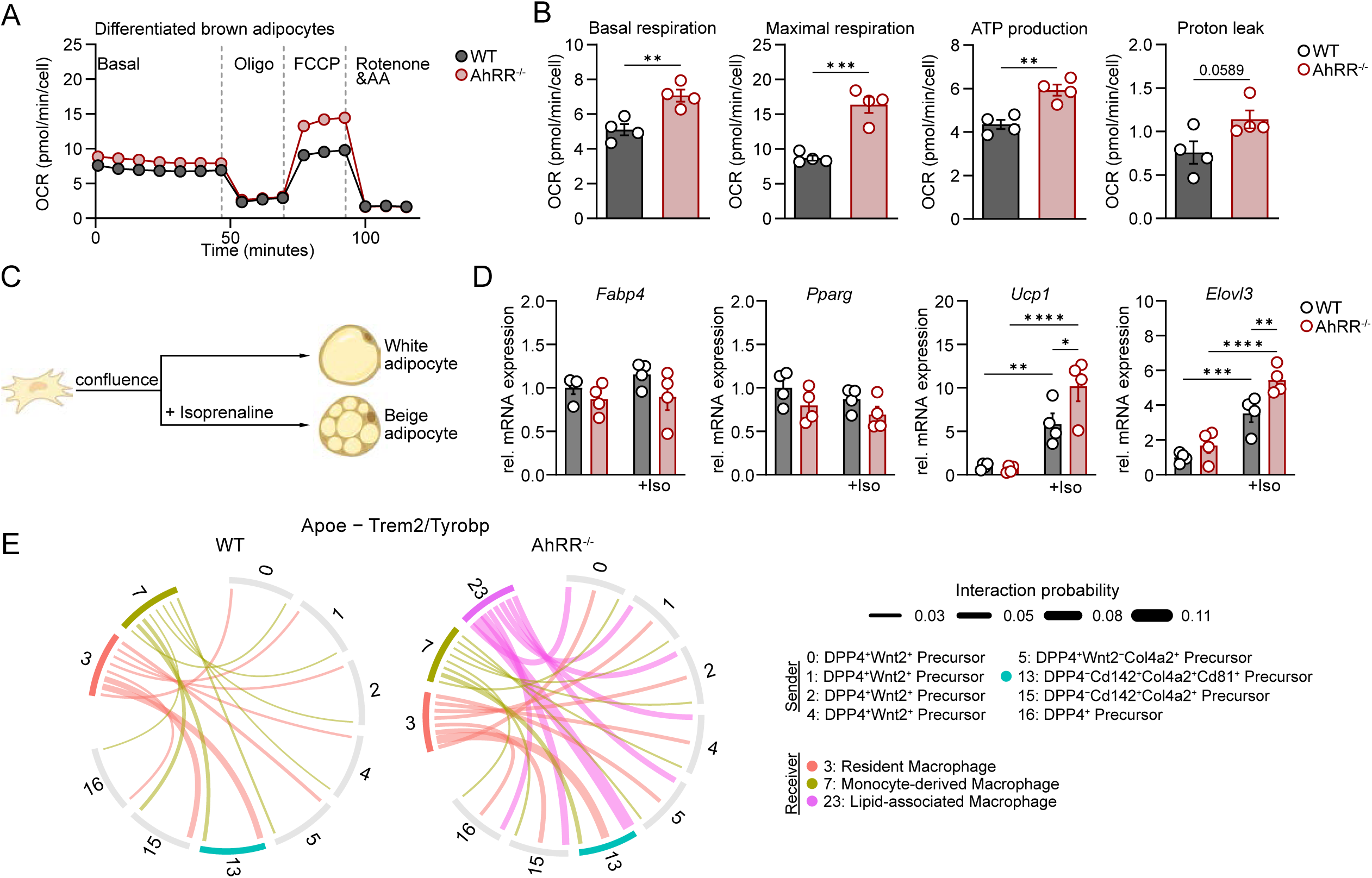
Adipocyte-intrinsic metabolic effects of AhRR deficiency. (**A-B**) Oxygen consumption rate (OCR) parameters, including basal and maximal respiration and ATP production, in differentiated brown adipocytes (BAs). n=4. (**C**) *In vitro* browning protocol using long-term isoprenaline treatment of white preadipocytes. (**D**) mRNA expression analysis of adipogenic (*Fabp4, Pparg*) and thermogenic (*Ucp1, Elovl3*) markers following differentiation of white adipocytes (WA) with or without Isoprenaline (Iso). n=4. (**E**) Circos plot depicting inferred communication networks for Apoe signaling via Trem2/Tyrobp. Chord color corresponds to the receiver cell type, and the width of the chord indicates the interaction probability (strength of communication). Each dot represents a biological independent sample. Error bars represent mean ± SEM. *p < 0.05, **p ≤ 0.01, ***p ≤ 0.001, ****p ≤ 0.0001. Data in (B) were analyzed by unpaired Student’s t-test and (D) by two-way ANOVA with Tukey multiple comparisons test.

Further CellChat analysis of our WATi single-cell RNA sequencing data set (Fig. 3D) was performed using adipocyte lineage populations as senders and macrophages/monocytes as receivers. Assessment of signaling probabilities identified an AhRR-dependent enrichment of preadipocyte-derived Apolipoprotein E (ApoE, encoded by *Apoe*) and Amyloid precursor protein (APP, encoded by *App*) signaling through TREM2 and its coactivator DAP12 (encoded by *Tyrobp*) in monocytes and macrophages (Fig. 5E, Suppl. Fig. 4A). Interestingly, TREM2 signaling has been described as pivotal for the development of the LAM transcriptional program and maintenance of metabolic homeostasis (Jaitin *et al*, 2019). Notably, this signaling pathway was particularly enriched in the interaction between CD81^+^ preadipocytes (Cluster 13) and macrophages. This suggests that lack of AhRR in adipocytes could foster an enhanced immunometabolic crosstalk between preadipocytes and macrophages, potentially contributing to the adipose tissue remodeling associated with increased thermogenic adipogenesis.

To directly determine the functional importance of the AhRR in adipocytes, mice in which AhRR was selectively knocked out in adipocytes were generated using Adiponectin^Cre^ mice (AhRR^fl/fl^ Apn^Cre^, hereafter AhRR^aKO^). The functionality and specificity of the generated AhRR^aKO^ mouse line was confirmed by evaluation of the deletion efficiency of the *Ahrr* gene locus in adipocytes using qPCR (Suppl. Fig. 4B-C). In white SVF-derived adipocytes differentiated *in vitro*, adiponectin-dependent Cre expression resulted in 90% deletion efficiency of *Ahrr* 12 days after induction of adipocyte differentiation (Suppl. Fig. 4B). In the whole WATg tissue, an *Ahrr* deletion efficiency of around 30% was achieved, whereas no *Ahrr* deletion occurred in the liver (Suppl. Fig. 4C).

Importantly, BAT isolated from naïve AhRR^aKO^ mice exhibited a significant increase in *ex vivo* OCR compared to AhRR^fl/fl^ controls, and 82% more UCP1-dependent respiration albeit not significant (Fig. 6A, Suppl. Fig. 4D). To further study the physiological relevance of AhRR in adipocytes, we housed AhRR^fl/fl^ and AhRR^aKO^ mice at 23°C. Loss of AhRR in adipocytes did not cause differences in EE or food intake at room temperature in comparison to AhRR^fl/fl^ mice (Fig. 6B, Suppl. Fig. 4E). In contrast, EE after long-term cold exposure was increased in AhRR^aKO^ after adjusting for variations in body weight (Fig. 6C), whereas no differences in food intake or body composition were detected between genotypes (Suppl. Fig. 4F-G), mirroring the effects observed in excised BAT from AhRR^aKO^ mice. Although the BAT weight similarly increased after cold exposure, loss of AhRR in adipocytes led to a denser BAT compared to AhRR^fl/fl^ controls, as depicted by the increased number of cells per area (Fig. 6D-E). In line with these results, elevated expression levels for *Ucp1*, *Elovl3* and *Tfam* were observed in the BAT of AhRR^aKO^ mice compared to AhRR^fl/fl^ mice (Fig. 6F). Consequently, the WATi of AhRR^aKO^ mice had similar weight but a significantly increased number of smaller lipid droplets together with higher *Ucp1, Elovl3* and *Pgc1a* expression in comparison to the WATi of cold-exposed AhRR^fl/fl^ mice (Fig. 6 G-I, Suppl. Fig. 4H). Together, these findings demonstrate that adipocyte-specific loss of AhRR is sufficient to enhance BAT mitochondrial respiration *ex vivo* and promote cold-induced thermogenic gene expression and EE *in vivo*.

**Figure 6:**
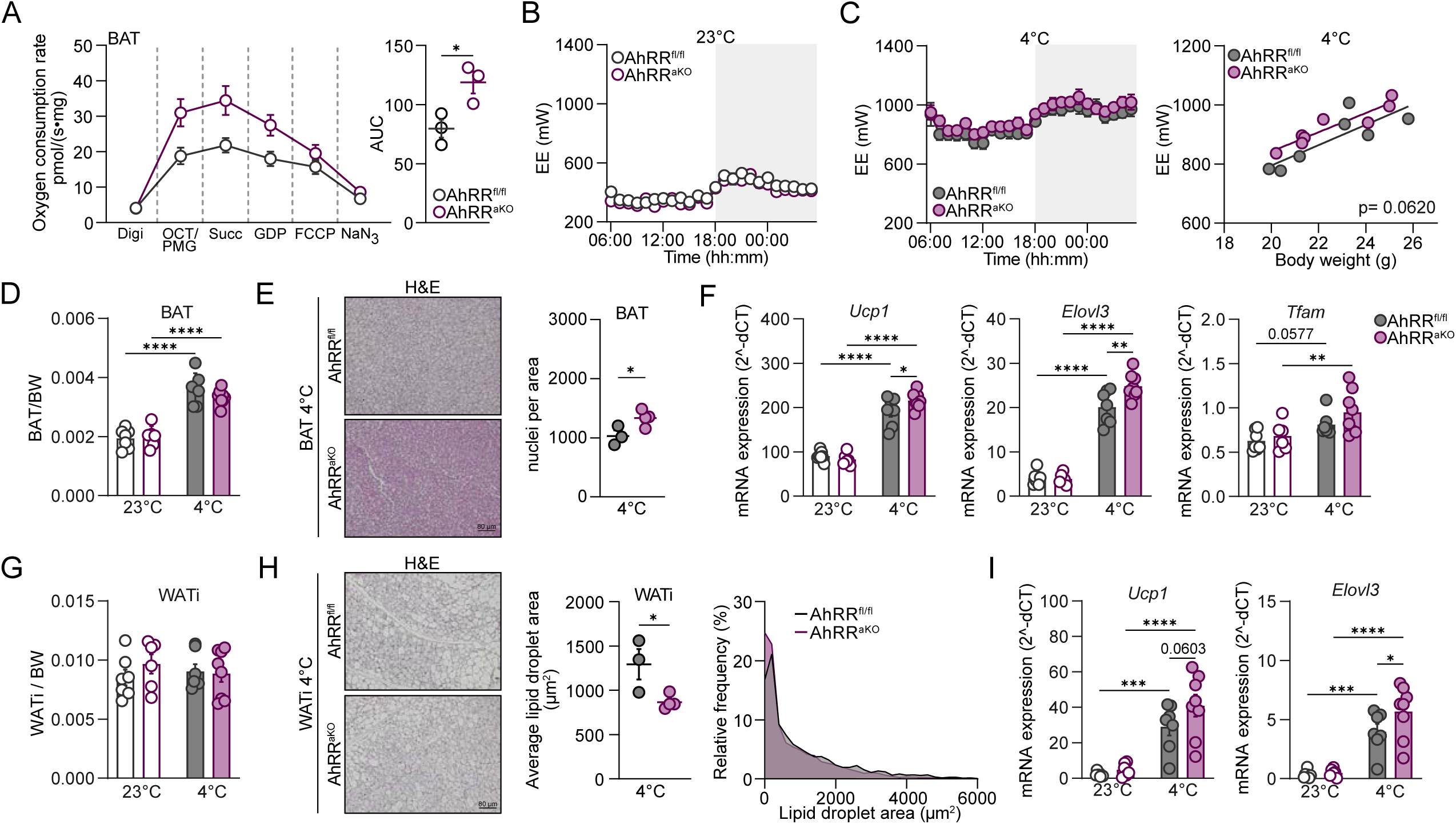
Adipocyte-specific AhRR deficiency enhances mitochondrial respiration and promotes thermogenesis. **(A)** *Ex vivo* OCR of BAT from naïve AhRR^aKO^ and AhRR^fl/fl^ mice. n=3.(**B**) EE from AhRR^aKO^ and AhRR^fl/fl^ mice housed at 23°C. n=10. (**C-I**) AhRR^aKO^ and AhRR^fl/fl^ mice housed for 1 week at 4°C. n=6-8. (**C**) EE (left) and ANCOVA (right). (**D**) BAT mass per body weight. (**E**) Representative H&E staining of BAT (left). Scale bars, 80 µm. Quantification of haematoxylin-stained nuclei per area (right). (**F**) *Ucp1, Elovl3* and *Tfam* mRNA expression in the BAT. (**G**) WATi mass per body weight. (**H**) Representative H&E staining of WATi. Scale bars, 80 µm. Average lipid droplet area in the WATi (left) and relative frequency of lipid droplet size (right). (**I**) *Ucp1* and *Elovl3* mRNA expression in the WATi. Each dot represents an independent mouse. Error bars represent mean ± SEM. *p < 0.05, **p ≤ 0.01, ***p ≤ 0.001, ****p ≤ 0.0001. Data in (A, E, H) were analyzed by unpaired Student’s t-test and (D, F, G, I) by two-way ANOVA with Tukey multiple comparisons test. Data in (B, C) were analyzed by two-way ANOVA and correlation to body weight was performed by simple linear regression.

In conclusion, our study identifies AhRR as a central regulator of adipose tissue plasticity and thermogenic adaptation, acting primarily through adipocyte-intrinsic mechanisms.

## Discussion

BAT and WATi serve as important regulators of metabolic homeostasis. Elucidating the signaling pathways that govern their responses to nutritional and environmental stimuli, including HFD and cold exposure, is essential for understanding the regulatory networks underlying their plasticity. Although several studies have investigated the role of AhR in metabolism, the contribution of AhRR to these effects remains poorly understood, as the characterization of AhRR has primarily focused on xenobiotic metabolism and inflammation (Nakano *et al*, 2025; Weighardt *et al*, 2024; Vogel *et al*, 2019; Brandstätter *et al*, 2016). In this study, we identify AhRR as a previously unrecognized regulator of thermogenic tissue remodeling.

It has been shown that functional BAT is positively associated with cardiometabolic health in humans (Becher *et al*, 2021; Gómez-Banoy *et al*, 2026). Moreover, maintenance of BAT integrity in individuals with obesity has been reported to be negatively correlated with visceral adipose tissue accumulation (Kulterer *et al*, 2022). Additionally, recent studies have highlighted the involvement of macrophages infiltrating BAT in response to diet-induced whitening (Fischer *et al*, 2020; Sciarretta *et al*, 2024). Fischer *et al*. demonstrated that macrophages are key contributors to BAT inflammation during thermoneutrality and HFD-induced whitening, accompanied by a progressive decline in *Ucp1* expression and thermogenic function (Fischer *et al*, 2020). In the context of DIO, AhRR deficiency exerted a protective effect on thermogenic adipose tissue homeostasis, consistent with our previous observations that AhRR-deficient mice are resistant to excessive weight gain, hepatosteatosis, and WATg expansion upon HFD (Graelmann *et al*, 2024). Here, we extend these findings by showing that BAT from AhRR-deficient mice is protected against whitening, loss of *Ucp1* expression, and immune cell infiltration, while WATi displays reduced mass, enhanced expression of thermogenic markers as well as markedly reduced macrophage and monocyte infiltration. Interestingly, these findings contrast with previous reports showing that AhR inhibition protects against DIO (Moyer *et al*, 2016), highlighting the potentially distinct metabolic consequences of inhibiting AhR itself versus its endogenous regulatory mechanisms. Collectively, our findings suggest that AhRR contributes to pathological adipose tissue remodeling during obesity, whereas absence of this regulatory mechanism maintains a more metabolically active and thermogenically competent adipose tissue phenotype during DIO.

Previous studies have shown that genetic deficiency of *Ahr* can protect against HFD-induced metabolic dysfunction, partly through increased EE (Xu *et al*, 2015). Based on the established inhibitory role of AhRR on AhR signaling, we initially hypothesized that loss of AhRR might enhance AhR-dependent effects on cold-induced whole-body metabolism. However, AhRR-deficient mice exhibited enhanced thermogenic responses rather than impaired thermogenic capacity after cold acclimation. AhRR-deficient mice responded to prolonged cold exposure by specifically upregulating thermogenic markers in the BAT and enhancing cold-induced reprogramming of the WATi. Thus, AhRR expression appears to impose a constraint on inducible thermogenic capacity, thereby limiting adipose tissue plasticity in response to environmental challenges.

A high-resolution single-cell RNA sequencing analysis of WATi from WT and AhRR-deficient mice enabled the identification of various immune and non-immune cell populations within the dataset, including preadipocytes, ECs, and immune cells. Comparison of the preadipocyte subclusters showed no substantial differences in their relative abundance between WT and AhRR-deficient mice. In contrast, detailed subclustering of myeloid cells revealed an elevated frequency of LAMs in AhRR^−/−^ mice, a population involved in lipid handling and metabolic regulation (Chavakis *et al*, 2023). Complementary lipidomic analyses indicated reduced basal TAG levels and a blunted TAG accumulation response in AhRR-deficient BMMs following LPS stimulation, suggesting that AhRR deficiency alters macrophage lipid metabolism by both cell-intrinsic AhRR-dependent mechanisms and tissue microenvironment.

In addition, intercellular interaction probability analysis indicated a strong crosstalk between LAMs and preadipocytes in the WATi of AhRR^−/−^ mice. Notably enriched was the Spp1-CD44 signaling pathway between LAMs and CD81^+^ preadipocytes (Cluster 13). Interestingly, CD81^+^ preadipocytes have been shown to give rise to beige adipocytes within the WATi (Oguri *et al*, 2020). Despite the pronounced alterations in the myeloid compartment of AhRR-deficient mice and the proposed crosstalk between LAMs and preadipocytes, myeloid-specific deletion of AhRR failed to recapitulate the thermogenic phenotype observed in global knockout animals exposed to cold, suggesting that myeloid cell-intrinsic AhRR deficiency alone is insufficient to drive the enhanced thermogenic response. Although the LysM^Cre^-driven gene deletion also affects neutrophils (Clausen *et al*, 1999), it is unlikely that AhRR plays a major role in these cells, as reporter analysis showed that AhRR expression in neutrophils is very low in WATi and undetectable in BAT. Hence, deficiency of AhRR in AhRR^mKO^ mice mainly affects monocytes and monocyte-derived macrophages. Recently, several studies have reported an intense remodeling in the immune landscape of the BAT from cold-exposed mice (Rosina *et al*, 2022; Burl *et al*, 2022), with macrophages shifting towards an anti-inflammatory and lipid-handling phenotype specialized in efferocytosis (Burl *et al*, 2022; Meyer *et al*, 2025). Although a subtle decrease in monocytes and macrophages was detected in the BAT of cold-exposed AhRR^mKO^ mice, which could hint towards a lower remodeling capacity, these changes did not translate into functional consequences at the tissue or whole organism level. These findings indicate that, although AhRR modulates immune cell behavior, its role in regulating thermogenesis is unlikely to be driven by myeloid cell-intrinsic mechanisms.

Instead, our findings point to adipocytes as an essential cellular compartment mediating the metabolic effects of AhRR deficiency. *In vitro* experiments demonstrated that AhRR-deficient BAs display increased basal and maximal respiration, as well as enhanced ATP production, indicating elevated mitochondrial activity. Moreover, AhRR-deficient WAs *in vitro* exhibited increased expression of thermogenic genes upon β-adrenergic stimulation, recapitulating the browning phenotype of WATi observed *in vivo*. Notably, excised BAT from mice with adipocyte-specific deletion of the AhRR displayed an overall higher oxygen consumption and elevated mitochondrial uncoupling compared to control mice. Importantly, AhRR^aKO^ mice showed increased EE, enhanced thermogenic gene expression, and increased adipose tissue remodeling under cold exposure. Together with our *in vitro* findings, these results provide strong evidence for an adipocyte-autonomous role of AhRR in restraining mitochondrial activity and thermogenic programming.

Interestingly, CellChat analysis revealed increased predicted communication probabilities from preadipocytes to macrophages. Among the identified interactions, APOE-TREM2 and APP-TREM2 signaling were particularly enriched. Furthermore, TREM2-associated signaling was more prominent in macrophages from AhRR-deficient mice. In addition, the increased abundance of LAMs in AhRR^−/−^ mice further contributed to the emergence of APOE–TREM2 interactions between preadipocytes and macrophages that were not detected in WT mice. Given the established role of TREM2 in macrophage lipid uptake and LAM function (Jaitin *et al*, 2019), these findings reflect an altered immunometabolic response in AhRR-deficient WATi. Such changes in macrophage lipid handling could contribute to the altered adipose tissue remodeling and reduced WATi mass observed in naïve AhRR-deficient mice.

Taken together, our CellChat analyses suggest that the enhanced thermogenic phenotype of AhRR-deficient mice may be associated with coordinated communication between adipocyte progenitors and immune cells. In this context, preadipocytes may communicate changes in their metabolic environment to macrophages through APOE/APP-associated signaling, while macrophages may, in turn, support thermogenic cell recruitment and differentiation through SPP1-CD44-mediated signaling. Together with our *in vivo* findings from adipocyte-specific AhRR deletion during cold exposure, these results could also imply active communication between mature adipocytes and macrophages; however, such interactions could not be adequately assessed in our current SVF-based single-cell RNA-sequencing dataset, as mature adipocytes are largely excluded during tissue dissociation and centrifugation, remaining in the floating fraction. Interestingly, Haque et al. reported that adipocyte-specific loss of AhR protects male mice against HFD-induced inflammation and macrophage infiltration. Although this finding is focused on the loss of AhR rather than AhRR, it further supports the involvement of adipocyte AhR signaling in regulating adipocyte-immune cell interactions. Hence, it could be hypothesized that disruption of the AhR signaling pathway in adipocytes might impact the communication between adipocytes and immune cells (Haque *et al*, 2023) and, subsequently, the response of AT to environmental stimuli. Accordingly, future single-nucleus sequencing approaches that also capture mature adipocytes will be required to determine whether such cell-cell interactions could occur in AhRR-deficient mice.

Taken together, we propose a model in which AhRR expression functions as a molecular brake on thermogenic capacity. In the absence of AhRR, adipocytes adopt a primed state characterized by enhanced mitochondrial activity and an increased ability to activate thermogenesis in response to cold stimuli. While adipocyte-intrinsic AhRR deficiency appears to be a major determinant of the enhanced thermogenic phenotype, the predicted (pre)adipocyte-immune cell communication suggests that changes in the immune microenvironment may further mediate thermogenic adipose tissue remodeling.

Collectively, our findings provide a foundation for further investigations into how AhRR influences adipocyte metabolism and intercellular communication within thermogenic adipose tissues, providing new insights into the integration of environmental sensing pathways and metabolic regulation. Thus, the AhR/AhRR axis may represent a potential target for modulating adipose tissue thermogenic plasticity.

## Acknowledgements

We would like to thank the following core facilities: Flow Cytometry Core Facility of the Faculty of Mathematics and Natural Sciences at the University of Bonn for providing support and instrumentation funded by the Deutsche Forschungsgemeinschaft – DFG project number 341039622. The Next Generation Sequencing (NGS) Core Facility and the Histology Core Facility at the Bonn Technology Campus, University of Bonn. The Core Facility Animal Gene-Editing of the Faculty of Mathematics and Natural Sciences at the University of Bonn.

This work was supported by the Deutsche Forschungsgemeinschaft (DFG, German Research Foundation) through 450149205 - TRR 333 (to I.F., A.P., J.H., D.W., and L.R.-S.), 432325352 - SFB 1454 (to I.F., C.T., D.W., and J.H.), under Germany’s Excellence Strategy – 390873048 - EXC 2151 (to I.F., D.W.), as well as the FOR 5489 (Project No WE2625/4-1) (to H.W.).

## Author contributions

Conceptualization, F.J.G., I.F., and L.R-S.; methodology, F.J.G, J.Y., M.J., S.H., B.N., Y.M., C.F., J.Z., D.W., H.W., and L.R-S.; investigation, F.J.G., J.Y., M.J., S.H., B.N., Y.M., C.F., P.H., J.Z., L.P., M.M., N.R-V., and L.R-S.; visualization, F.J.G. and L.R-S.; Data curation, F.J.G., J.Y., and L.R-S.; validation, F.J.G. and L.R-S.; software, J.Y. and S.H.; funding acquisition, D.W., C.T., A.P., J.H., H.W., I.F., and L.R-S.; resources, D.W., C.T., A.P., J.H., H.W., and I.F.; supervision, H.W., I.F., and L.R-S.; writing – original draft, F.J.G and L.R-S.; and writing – review and editing, F.J.G., H.W., I.F., and L.R-S.

## Methods

### Animal studies

#### Housing conditions

All mice were bred and maintained in individually ventilated cages, under specific pathogen-free conditions. AhRR^−/−^, AhRR^fl/fl^, AhRR^mKO^, AhRR^aKO^, and AhRR^EGFP^ mice were bred at the animal facility (LIMES-GRC) of the LIMES Institute, Bonn, Germany. WT and littermate mice served as controls. All mice were maintained on a C57BL/6JRcc background.

Mice used for the experiments were bred according to institutional and German guidelines for animal care. For *in vivo* experiments, mice were age-matched within 2 weeks and randomly assigned to treatment groups. All experiments were performed according to German guidelines for animal experimentation and approved by the Landesamt für Verbraucherschutz und Ernährung, Nordrhein-Westfalen, Germany (81-02.04.2019.A262 and 2024-280-Grundantrag).

#### Dietary intervention studies

For dietary intervention studies, age-matched male mice were fed a high-fat diet (HFD, 60 kJ% fat, ssniff EF acc. D12492) or a matched purified control diet (CD, 13 kJ% Fat, ssniff EF acc. D12450 LS) *ad libitum* for 14 weeks, starting at 7-9 weeks of age when first used. At the end of the feeding experiment, organs were harvested and processed for downstream analysis.

#### Energy Expenditure

Oxygen consumption was measured using the PhenoMaster (TSE Systems) system for 120 s per cage every 16-24min for 24 h. Mice were maintained on a daily cycle of 12 h light (06:00– 18:00) and 12 h darkness (18:00–06:00) and were allowed free access to chow and water. For long-term cold exposure measurements, 7-8-week-old mice were transferred to the TSE PhenoMaster and acclimatized to single housing in metabolic cages at 23°C for 2 days, followed by 3 days at 16 °C and kept at 4°C for a week. Energy expenditure in mW was calculated using the Heldmaier equation (Heldmaier, 1975; Grein *et al*, 2026).

#### Body composition analysis

The body composition was determined by Nuclear magnetic resonance spectroscopy (NMR) on the last experimental day after indirect calorimetry, using a table Bruker Minispec (Bruker Minispec LF50H).

### Analysis of adipose tissue

#### Isolation of stromal vascular fraction (SVF) from adipose tissues

BAT or WATi was excised and minced with scissors. The organ pieces were incubated in a digestion mix of DMEM containing 2 mg/mL Collagenase II (Worthington), and 3 mg/mL FFA-free BSA for 30-45 minutes upon regular shaking at 37°C. The digestion was stopped using 20% FCS in PBS, and the cells were centrifuged (5 min, 200 g, 4°C). The floating fraction containing mature adipocytes was discarded, and the cell suspension was filtered through a 70 µm filter. After centrifugation (10 min, 200 g, 4°C), red blood cell lysis was performed for 3-5 minutes on ice. The lysis reaction was stopped with FACS buffer (2 mM EDTA and 1% FCS in PBS) or 0.5% BSA in PBS for single-cell sequencing. The cells were centrifuged (10 min, 200 g, 4°C), resuspended in appropriate buffer, and subjected to flow cytometry or single-cell RNA sequencing.

#### Flow cytometry with adipose tissues

Following SVF isolation from BAT and WATi, cells were resuspended in FACS buffer and transferred into a 96-well plate. After centrifugation, the cell pellet was resuspended in FACS buffer containing 1% Fc-block (anti CD16/32) and 4% rat serum for 20 minutes at 4°C, followed by a surface marker staining using a fluorescently labelled antibody mix containing 1:1000 Fixable Viability Dye eFluor 780 for 30 minutes at 4°C. After washing the stained samples with FACS buffer and filtering through a 70 µm filter, data were recorded using a FACSymphony A5 (BD BioSciences) and analyzed in FlowJo Software (v10). To exclude debris, samples were gated based on FSC-H/SSC-H, and subsequently, single cells were selected using FSC-A/FSC-H and SSC-A/SSC-H. Dead cells were excluded before gating based on antibody staining to identify target cell populations.

Cells were gated for living CD45^+^ and CD45^−^ cells. Endothelial cells were identified as CD31^+^ cells, whereas preadipocytes were characterized as PDGFRα^+^ cells. Preadipocyte subsets in WATi were distinguished by their expression of DPP4 and ICAM1. Neutrophils were identified as CD11b^+^ Ly6G^+^ and eosinophils as CD11b^+^ Siglec-F^+^ cells. Macrophages were identified as CD11b^+^ F4/80^+^ cells. DCs were gated as CD11c^+^ MHCII^+^ cells, and monocytes were identified as CD11b^+^ Ly6C^+^ cells.

#### Single-cell RNA sequencing

The WATi SVF was isolated and the resulting cell suspensions were counted and resuspended in 0.5% FFA-free BSA in sterile DPBS with 1 µM flavopiridol, adjusting the concentration to 1000 cells/µL and ensuring a minimum viability of 75%. 16,000 cells per sample were loaded on a 10x Genomics Chromium Chip (Ref. 1000120) with 10x barcoded Gel Beads (Ref. 1000129). After running the 10x Chromium Controller, a reverse transcription reaction was performed to obtain 10x barcoded cDNA. For cDNA amplification and library production, all steps were performed according to the Chromium Next GEM Single Cell 3ʹ Gene Expression v3.1 (Dual Index) User Guide A (Ref. 1000269). For sequencing library production, 25% of the generated cDNA were used, following the 10x Genomics manual and using Dual Index TT Kit Set A (Ref. 1000215). Quality control of the amplified nucleic acids after cDNA and library production was performed using a High Sensitivity D5000 assay on an Agilent Tape Station 2200 system, and DNA concentrations were determined with a Qubit high-sensitivity dsDNA assay. After library preparation, the samples were handed over to the NGS core facility (University Clinic Bonn) for Illumina 3’ Sequencing on a NovaSeq6000 platform using an S2 flow cell to achieve a minimum coverage of 50,000 reads/cell.

#### Transcriptomics analysis (sc-RNA seq)

After sequence alignment to the mouse genome (mm10-2020-A) using CellRanger v7.0.0, downstream data analysis was performed using the Seurat software package (V4.1.0) for analysis and exploration of single-cell transcriptomic datasets following the Seurat standard pipeline (Hao *et al*, 2024). In brief, during pre-processing, low-quality and doublet cells were removed using the following filtering criteria: 300 < nFeature_RNA < 6000 and percent.mt <5. Datasets generated across different experimental days and cohorts were subsequently integrated using shared features defined by FindIntegrationAnchors (Stuart *et al*, 2019). After sample pre-processing, quality control to filter out cells of low quality or with doublet behavior, and data integration, 49,119 cells were used for further analysis (11,501 WT CD, 11,390 AhRR^−/−^ CD, 15,480 WT HFD, 10,748 AhRR^−/−^ HFD cells). Cells were then clustered using a shared nearest neighbor (SNN)-based algorithm using the first 30 principal components with a clustering resolution of 0.5. Cell type annotation was performed using canonical marker panels derived from published studies (Emont *et al*, 2022; Sárvári *et al*, 2021). Doublets identified after annotation were excluded from downstream analysis. Cluster analysis for endothelial cells was performed using FindSubCluster function with default parameters. Gene Set Enrichment Analysis (GSEA) was performed to assess the enriched pathway in macrophages using clusterProfiler (V4.10.1). Finally, cell-cell communication analysis was performed using CellChat (V2.1.2) with standard parameters (Jin *et al*, 2021). Predicted communication pathways between preadipocytes and myeloid cells were assessed using standard parameters.

### Histological analysis

#### Tissue fixation

WATi and BAT were fixed in 4% Roti-HistoFix overnight and dehydrated using ethanol and xylene. Dehydrated tissues were embedded in paraffin and cut at 5 µm thickness. Sections for staining were heated for 25 minutes at 65°C, deparaffinized using two steps of xylene and descending concentrations of ethanol (100%-96%-90%-80%-70%), and hydrated to distilled water.

#### Haematoxylin and eosin (H&E) staining

H&E staining was performed as previously described (Graelmann *et al*, 2024). Images were acquired using a Keyence BZ-9000 microscope. The lipid droplet size in WATi was determined using the Measure and Label Macro for Fiji (Parlee *et al*, 2014). Images were processed and nuclei density in BAT was assessed using MIPAR image processor (SciSpot Scientific Solutions).

#### UCP1-HRP Staining

Paraffin-embedded samples from WATi were cut and deparaffinized. Antigen retrieval was performed with 10 mM Sodium Citrate Buffer (pH 6) at 85°C for 50 minutes. After treatment with BloxAll Blocking Solution (VectorLabs, Cat.-No. SP-6000), samples were blocked with 2% goat serum for 30 min and stained using a primary UCP1 antibody (1:75) (custom made, Thermo Fisher Scientific) overnight. Incubation with a secondary antibody conjugated with horseradish peroxidase (SignalStain Boost IHC; Cell Signaling, 8114S) was performed for 1 h at room temperature. The HRP substrate reaction was performed with DAB (ImmPACT DAB Substrate Kit, Peroxidase, Cat.-No. SK-4105). Images were acquired with a Keyence BZ-9000 microscope.

### 2D adipocyte culture

#### SVF-derived brown adipocyte isolation and differentiation

Isolation, expansion and differentiation of immortalized BAT-derived mesenchymal stem cells from WT and AhRR^−/−^ newborn mice was performed as previously described (Reverte-Salisa *et al*, 2024). Cells were seeded and differentiated in a 24-well XF Cell Culture Microplate (Agilent Technologies, 100777-004) for Seahorse Mito Stress Test.

#### SVF-derived white adipocyte isolation and differentiation

Isolation, expansion and differentiation of primary WATi-derived mesenchymal stem cells was performed from 2-3 7- to 11-week-old WT and AhRR^−/−^ male mice as previously described (Reverte-Salisa *et al*, 2024).

*In vitro* browning: primary white adipocytes were treated with 1 µM Isoprenaline throughout differentiation (day 0 to day 12). *Ucp1* was assessed at the end of differentiation as a marker for beige cells.

### RNA isolation and quantitative RT-PCR (qRT-PCR) analysis

RNA isolation was performed as previously described by Zhang et al, 2023 and the RNA concentration was quantified using a NanoDrop spectrophotometer. cDNA was synthesized using a mixture of OligoDT, dNTP, DTT, RiboLock, and Superscript RevertAid reverse transcriptase (RT) in 5x RT buffer (ThermoFisher Scientific). mRNA expression of the target genes was quantified using a RealTime-Cycler CFX96 (Biorad) and Luna Universal qPCR Master Mix (NEB) with appropriate primer pairs (see Table ). Gene expression was normalized to *Hprt* as housekeeping gene and depicted as mRNA expression relative to the housekeeping gene as calibrator.

**Table 1:**
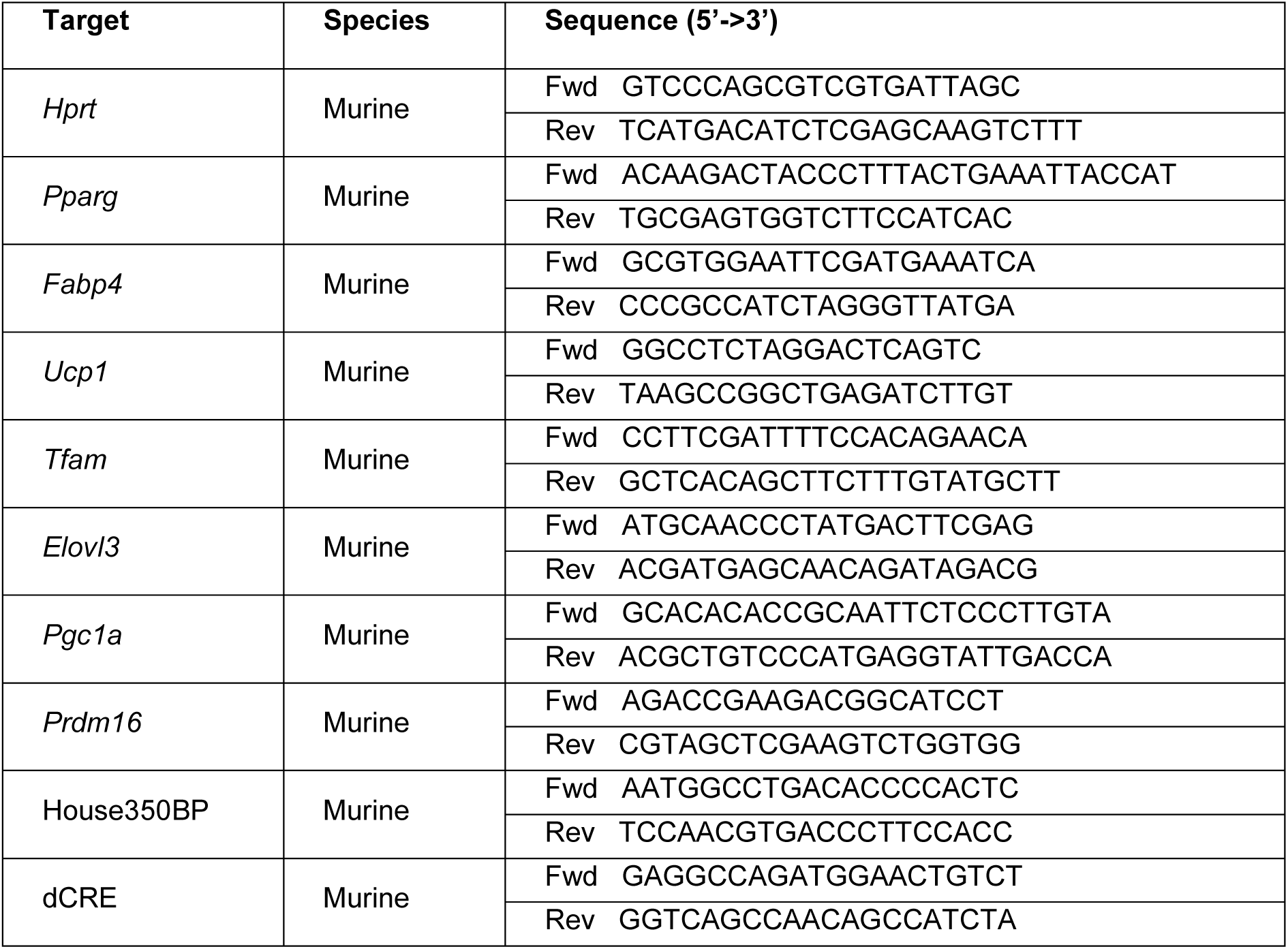
qPCR Primers.

### Analysis of deletion efficiency by qPCR from genomic DNA

The efficiency of *Ahrr* deletion in AhRR^fl/fl^ Apn^Cre^ mice was evaluated by qPCR. Genomic DNA was extracted through phenol-chloroform from SVF-derived adipocytes or snap-frozen organs. Isolated genomic DNA was used for qPCR analysis to assess Cre-dependent *Ahrr* deletion as previously described, using dCRE primers to amplify the deleted AhRR-flox allele after successful recombination and a control fragment generating a signal in control and Cre samples for comparison (Table ) (Graelmann *et al*, 2024). The dCre qPCR was performed with 50 ng DNA input per run and normalized to a housekeeping gene (house350BP primers). Expression levels of dCre were estimated using a standard curve. The standard curve was generated by mixing WT and AhRR^−/−^ DNA samples at different ratios.

### Lipidomics of bone marrow-derived macrophages (BMM)

Isolation of BMM was performed as previously described (Graelmann *et al*, 2024). BMM were reseeded in a 6 well plate in a density of 1.000.000 cells per well and treated with or without LPS (100ng/ml) for 24h.

#### Lipid extraction from cells

Lipids from the cells were extracted by addition of 500 µL extraction mix (CHCl_3_/MeOH 1/5 containing internal standards: 500 pmol PE (33:1-d7), 944.8 pmol PC ((33:1-d7)), 197 pmol PS (31:1), 161 pmol PI (34:0), 122 pmol PA(31:1), 51 pmol PG (28:0), 80 pmol LPA (17:0), 70 pmol LPC (17:1), 76 pmol LPE (17:0), 64 pmol Cer (17:0), 480 pmol SM (18:1-d9), 680 pmol TG (50:1-d4), 223 pmol CE (17:1), 110.4 pmol HexCer ((d18:1/12:0) 128 pmol DG (31:1), 103 pmol MG(17:1), 208 pmol MAG (17:1), 92 pmol Car (15:0)).

Cells were sonicated for 1 min and lipids were collected. After centrifugation (20,000 g, 2 min), supernatants were retrieved and mixed with 200 µL CHCl_3_ and 800 µL 1 % acetic acid. Samples were briefly shaken and centrifuged (20,000 g, 2 min). The upper aqueous phase was removed, and the lower phase was transferred into a new tube and evaporated in a speed vac (45°C, 10 min). Spray buffer (8/5/1 2-propanol/MeOH/water, 10 mM ammonium acetate) was added and samples were sonicated for 5 min.

All solvents were HPLC grade or LC-MS grade purchased from VWR International GmbH (Darmstadt, Germany) and Merck KGaA (Darmstadt, Germany).

#### Lipidomics analysis

All samples were separately infused at 10 μl/min into a Thermo Q Exactive Plus spectrometer equipped with the HESI II ion source for shotgun lipidomics. MS1 spectra (resolution 280 000) were recorded in 100 m/z windows from 250 to 1200 m/z (positive mode) followed by recording MS/MS spectra (resolution 70 000) by data independent acquisition in 1 m/z windows from 250 to 1200 (positive mode). Raw files were converted to .mzml files and imported into and analyzed by LipidXplorer software using custom mfql files to identify sample lipids and internal standards. For further data processing, absolute amounts were calculated using the internal standard intensities. Samples were normalized to total lipid content (mol%).

### *Ex vivo* oxygen consumption

Measurements were performed using an Oxygraph 2K respirometer (Oroboros Instruments). Daily calibration of electrodes and instrumental background correction were performed according to manufacturer’s protocol. 4-7 mg of BAT was excised and incubated at 37°C for 30 min before oxygraphic measurements. Roughly minced tissue was transferred to the oxygraph chamber containing 2 mL MiR05 buffer. *Ex vivo* respiration levels were recorded in 2 s intervals under continuous magnetic stirring at 750 rpm and 37 °C. After reaching stable flux per volume, the following compounds were injected sequentially: digitonin [Digi, 25 μg/mL], Octanoylcarnitine [OCT, 1 mM], sodium pyruvate dissolved in a mixture of malate and glutamate [PMG, 5 mM, 2 mM, 10 mM], succinate [Succ 10 mM], guanosine 5′-diphosphate sodium salt [GDP, 2 mM], carbonyl cyanide-(trifluoromethoxy) phenylhydrazone [FCCP; 0.5 μM/step] and sodium azide [NaN_3_, 50 mM]. FCCP was titrated in several steps until maximum respiration was achieved.

Data analysis was conducted in DatLab (Version: 8.3.0). Stable ranges in the O_2_ flux per volume [pmol·s-1·mL-1] after each titration of substrate was identified and marked. Respiration rates were normalized to the wet tissue weight to obtain the specific flux [pmol·s-1·mg-1]. The specific flux after the titration of sodium azide was subtracted from previous measurements to correct for non-mitochondrial respiration. Differences in the UCP1-dependent mitochondrial respiration were assessed with the following equation: UCP-1-dependent respiration [pmol·s-1·mg-1] = Specific flux SUC [pmol·s-1·mg-1] - Specific flux GDP [pmol·s-1·mg-1]

### Seahorse Mito Stress Test

2-4 × 10^4^ immortalized BAs were seeded in a 24-well XF Cell Culture Microplate (Agilent Technologies, 100777-004). Cells were differentiated to mature adipocytes. The assay was performed on mature adipocytes. The medium was exchanged to XF DMEM medium pH 7.4 (Agilent Technologies, 103575-100) with addition of 25 mM glucose (G8270, Sigma-Aldrich), 2 mM glutamine (G9003, Sigma-Aldrich) and 2 mM sodium-pyruvate (P5280, Sigma-Aldrich) and incubated in this medium for 1 h at 37 °C. Oxygen consumption rate measurements were performed followed by the sequential addition of 2 µM oligomycin, 1 µM FCCP and 0.5 µM rotenone/antimycin (Agilent Technologies, 103015-100). All above experimental procedures were carried out at 37 °C. The basal and maximal respiration were determined and the results are expressed in pmol min^−1^ and normalized to the cell number.

### Statistics

All statistical tests were performed with GraphPad Prism 8 or later versions. For comparison of two groups, unpaired Student’s t-test or multiple t-tests with multiple comparisons correction (Holm-Sidak method) were used. For comparison of three or more groups, one-way analysis of variance (ANOVA) with Tukey multiple comparisons test was carried out. For grouped analysis for comparison of two groups at different temperatures, two-way ANOVA with Tukey multiple comparisons test was performed. Shapiro-Wilk normality test was used to confirm normal distribution.

Statistics, thresholds, and cut-offs used for the single-cell sequencing analysis of WATi are described under *Transcriptomics analysis*.

All data are shown as mean ± SEM. Outliers were removed using Grubbs’ (alpha=0.05) or ROUT method (Q=1%). Data points represent biological replicates, and the number of replicates is indicated in the figure legends.

## Data and Code Availability

The raw and processed sequencing data generated in this study have been deposited in the Gene Expression Omnibus (GEO). All scripts used for data preprocessing, integration, downstream analysis and figure generation are publicly available on GitHub.

## Supplementary Figure captions

**Suppl. Fig. 1: Baseline metabolic characterization of AhRR-deficient mice and response to cold exposure.** (**A-C**) AhRR^−/−^ and WT mice housed at 23°C. (**A**) Body weight. n=17-18. (**B**) Adipose tissue weights across depots. n=10. (**C**) Food intake. n=7-8. (**D-E**) AhRR^−/−^ and WT mice housed at 16°C for 3 days. (**D**) Body weight. n=7-8. (**E**) Food intake. n=7-8. (**F**) Food intake of AhRR^−/−^ and WT mice housed at 4°C for 1 week. n=7-8. Each dot represents a biological independent animal. Error bars represent mean ± SEM. *p < 0.05. Data in (B) were analyzed by two-way ANOVA followed by Fisher’s LSD test between tissue depots.

**Suppl. Fig 2: Lack of AhRR affects macrophage lipid metabolism. (A-B)** Quantification of AhRR-expressing cells using AhRR^EGFP^ reporter mice in the SVF of the (**A**) BAT and (**B**) WATi. n=6-7. Neut: Neutrophils; Eos: Eosinophils; DCs: Dendritic cells; Mac: Macrophages; Mono: Monocytes; ECs: Endothelial cells; Preadipo: Preadipocytes; P1: DPP4+ ICAM1-; DP: DPP4+ ICAM1+, P2: DPP4- ICAM1+. (**C**) UMAP projection of all WATi cells of the myeloid immune cell compartment split by genotype. (**D**) Gene ontology enrichment analysis of lipid-associated macrophages (LAM; Cluster 23) (left) and LAM frequencies (right). (**E**) Lipidome profile of WT and AhRR^−/−^ bone marrow-derived macrophages (BMMs) under basal conditions, and following LPS stimulation. n=3. (**F**) Triglyceride (TAG) levels. n=3. (**G**) CellChat analysis of intercellular communication within the WATi SVF. Matrix representation of predicted signaling interactions between immune cells and adipocyte precursor cells. Color intensity corresponds to the strength of inferred communication probabilities. Each dot represents a biological independent animal. Error bars represent mean ± SEM. *p < 0.05, **p ≤ 0.01, ***p ≤ 0.001. Data in (F) were analyzed by two-way ANOVA with Tukey multiple comparisons test. Statistics used for the single-cell sequencing analysis in (D, G) are described under *Transcriptomics analysis*.

**Suppl. Fig. 3: Phenotypic characterization of myeloid-specific AhRR-deficient mice after long-term cold exposure.** n=3-6. (**A**) Body weight. (**B**) Body composition. (**C**) Food intake. (**D**) mRNA expression profile of the WATi of mice housed at 23°C or at 4°C for 1 week. (**E-F**) Flow cytometric analysis of total cell counts of the BAT SVF non-hematopoietic cell subsets. Endothelial cells (ECs) were identified as CD45^−^ CD31^+^ cells, whereas preadipocytes were characterized as CD45^−^ PDGFRα^+^ cells. (**G-H**) Flow cytometric quantification of ECs and preadipocyte populations in WATi SVF. Preadipocyte subsets in WATi were distinguished by their expression of DPP4 and ICAM1 (P1: DPP4^+^ ICAM1^−^; DP: DPP4^+^ ICAM1^+^; P2: DPP4^−^ ICAM1^+^) (Merrick *et al*, 2019). Each dot represents a biological independent animal. Error bars represent mean ± SEM. *p < 0.05, **p ≤ 0.01, ***p ≤ 0.001, ****p ≤ 0.0001. Data in (A, C, D, E, F, G, H) were analyzed by two-way ANOVA with Tukey multiple comparisons test.

**Suppl. Fig. 4: Adipocyte-intrinsic metabolic effects of AhRR deficiency.** (**A**) Circos plot depicting inferred communication networks for App signaling via Trem2/Tyrobp. Chord color corresponds to the receiver cell type, and the width of the chord indicates the interaction probability (strength of communication). (**B**) Deletion efficiency estimated by qPCR analysis of the amplification product of the deleted *Ahrr* locus (deltaCre) in AhRR^fl/fl^ Apn^Cre^ (AhRR^aKO^) and AhRR^fl/fl^ differentiating white adipocytes in comparison to an AhRR standard. n=3. (**C**) Deletion efficiency estimated by qPCR analysis of the amplification product of the deleted *Ahrr* locus (deltaCre) in liver and WATg from AhRR^fl/fl^ Apn^Cre^ and AhRR^fl/fl^ mice in comparison to an AhRR standard. n=3. (**D**) UCP1-dependent respiration of excised BAT. n=3. (**E**) Food intake of AhRR^aKO^ and AhRR^fl/fl^ mice housed at 23°C. n=10. (**F-H**) AhRR^aKO^ and AhRR^fl/fl^ mice housed at 4°C for 1 week. n=3-4. (**F**) Food intake. (**G**) Body composition. (**H**) *Pgc1a, Prdm16* and *Tfam* expression in the WATi. Each dot represents a biological independent animal. Error bars represent mean ± SEM. *p < 0.05, **p ≤ 0.01, ***p ≤ 0.001, ****p ≤ 0.0001. Data in (H) were analyzed by two-way ANOVA with Tukey multiple comparisons test.

